# Integrating phylogenomics and temporal approaches to harmonize higher-level classification in *Pezizomycotina* (*Ascomycota*)

**DOI:** 10.64898/2026.12.21.775721

**Authors:** D. Calzoni, P. K. Divakar, F. Dal Grande, H. T. Lumbsch, A. Pasinato, G. Singh

## Abstract

While higher taxonomic ranks have robust distinctive traits and species are biologically defined, some ranks are conceptual frameworks often obscured by evolutionary processes like horizontal gene transfer, gene loss, and convergent evolution. Because morphological and ecological traits can misrepresent evolutionary relationships, complementary criteria are needed to define higher-level classifications. Although harmonized methods exist for fungal families and genera, a unified approach for classes, subclasses, and orders remains lacking. Here, we implement divergence split ranges and temporal banding to a time-calibrated Maximum Likelihood phylogenomic tree inferred from 67 single-copy orthologous genes of over 900 Pezizomycotina taxa, encompassing nine accepted classes, 69 orders, and 142 families. We found that Ascomycota classes and subclasses diverged between 405–193.50 Mya and 236.38–152.76 Mya, respectively. A temporal banding approach identified supported intervals for classes (188.80–283.20 Mya), subclasses (139.20–208.80 Mya), and orders (70.75–212.25 Mya). The resulting tree topology was largely congruent with prior fungal phylogenies, except for the recently revised class Lichinomycetes, which formed diverse clades and a soft polytomy. Based on these findings, we propose that temporal intervals along with expert taxonomic revision provide a robust framework for establishing a unified, evolutionarily informed Ascomycota classification system.

## Introduction

Among taxonomic ranks, species is the only one with a clear biological basis - typically defined by reproductive isolation (biological species concept) or shared morphological traits (morphological species concept) (Queiroz 1998; Xu 2020, Chethana et al. 2021, Lücking et al. 2021). On the other hand, higher taxonomic ranks—including genera, orders, and classes remain arbitrary, often reflecting historical conventions based on shared phenotypic traits for practical and comparative purposes rather than evolutionary coherence, serving primarily as conceptual tools designed to organize the immense diversity of living organisms. While certain traits reliably identify higher ranks such as phyla - Ascomycota produce sexual spores in asci and typically have septate hyphae, whereas Basidiomycota produce spores on basidia (Hibbett et al. 2007, Wijayawardene et al. 2020) - at intermediate ranks, evolutionary processes such as horizontal gene transfer, gene loss, and convergent evolution blur trait boundaries, causing incongruence between phylogeny and trait distribution (Stewart et al. 2014, Som 2015, Steenwyk et al. 2023). The phylum Ascomycota, for instance, encompasses taxa with an extraordinary diversity of lifestyles, morphologies, reproductive and nutritional modes, including the taxonomic position of many taxa categorized as *incertae sedis* (Beimforde et al. 2014, Shen et al. 2020, Díaz-Escandón et al. 2022). This diversity underscores the need for alternative approaches and more robust criteria that can be used in combination with phenotypic traits to more clearly define and delineate higher taxonomic ranks.

A promising approach to harmonize higher-rank classification, among many proposed, is the use of relative evolutionary divergence, or split range, as a criterion for delineating taxonomic ranks above the species level (Beimforde et al. 2014, Shen et al. 2020, Díaz-Escandón et al. 2022). One of its key advantages lies in its wide applicability, e.g., across entire phyla and subphyla, enabling a more consistent and synchronized taxonomic framework. This temporal banding method would be useful to revise and support both current and future delineations of taxonomic ranks at similar levels. This approach has already been successfully applied in several groups, including *Agaricus*, for higher-level classification in Lecanoromycetes, and for the taxa within the family Parmeliaceae (Ascomycota, Lecanoromycetes) (Zhao et al. 2016, Divakar et al. 2017, Kraichak et al. 2017).

More recently, divergence times within *Basidiomycota* were assessed to evaluate the concordance of split ranges across different taxonomic categories (He et al. 2024). Within Dothideomycetes, divergence ranges for the subclasses, orders, and families have been proposed (Liu et al. 2017). While it has inherent limitations, such as overlooking evolutionary and substitution rate disparities, the use of the split range as a criterion can also provide an objective framework for organizing diversity above the species level. In the phylum Ascomycota, most taxonomic categories above the genus and species level have yet to be systematically evaluated for their consistency with split range patterns and the implementation of the temporal banding approach.

In this study, we aim to provide a robust, dated phylogeny of the phylum Ascomycota to infer the most logical divergence-based split ranges for the classes, subclasses, and orders within this phylum. Specifically, we infer the evolutionary relationships among fungal classes within the phylum *Ascomycota* using a species tree constructed from 67 single-copy orthologous genes and 21,494 informative amino acid sites, calibrated with fossil evidence to estimate divergence times. Based on these estimates, we propose a time-bounded framework for the ranks of class, subclass, and order within Ascomycota. This is further supported by a temporal banding approach that incorporates error margins, providing a statistically informed framework that strengthens the validity of the split ranges of the taxonomic categories and offers additional evidence for future refinement and establishment of these ranks. Our study is based on a comprehensive dataset of publicly available genomes, with deliberate inclusion of early diverging lineages wherever available. To our knowledge, this represents the first attempt at a systematic temporal-based approach to higher-level taxonomic ranks in Ascomycota using robust phylogenomic data.

## Methods

### Dataset

The study comprises a dataset of 457 species from nine out of eleven currently accepted classes of Pezizomycotina (Ascomycota), representing eight subclasses and 69 orders (Blanco et al. 2005; Prieto and Wedin 2013; Hyde 2024). The most represented classes are Lecanoromycetes (114 species), Pezizomycetes (78 species), and Leotiomycetes and Sordariomycetes (53 species), followed by Dothideomycetes, Eurotiomycetes, Lichinomycetes (Díaz-Escandón et al. 2022; Prieto et al. 2024), Orbiliomycetes, and Arthoniomycetes (Table 2; Supplementary Table S1). Over 500 species (516) of phylum Basidiomycota, Blastocladiomycota, Chytridiomycota, Holomycota, Mucoromycota, Taphrinomycota*, Zoopagomycota* were included in the analysis to enlarge the phylogenetic signal from the fungal tree of life and ensure a more accurate time calibration inference. Later in the analysis they were considered as outgroups. All 973 genomes were downloaded from the NCBI genome database or JGI MycoCosm. Assembly statistics and genome completeness were calculated via BUSCO v5.2.2 using lineage -l fungi_odb10 and mode -m genome (Simão et al. 2015; Seppey et al. 2019; Manni et al. 2021).

### Phylogenomic analyses

Phylogenetic analysis was carried out with the BUSCO phylogenomics utility script (McGowan, 2023), which allows the construction of a concatenated supermatrix alignment (--supermatrix-only) from BUSCO proteins. We included only single-copy and complete BUSCO genes that were present in at least 92% of the samples (--psc 92). For each identified single-copy ortholog, multiple sequence alignment was performed using the MUSCLE algorithm (Edgar 2004). Ambiguously aligned regions were removed with trimAI (Capella-Gutiérrez et al. 2009), and single orthologous sequences were then concatenated into a single supermatrix for phylogenetic analysis. Phylogenetic analyses were conducted using IQ-TREE2 with the best-fit model automatically selected by ModelFinder (Nguyen et al. 2015; Minh et al. 2020), producing a Maximum Likelihood tree. All phylogenomic tree topologies were visualized with iTOL v.6 (Letunic & Bork 2021) and figures edited with Inkscape.

### Fossil calibration and Temporal banding

The divergence times for the concatenated tree were calculated with IQ-TREE2 (-date), which implements the distance-based calibration method LSD2 (least square dating). It minimizes the square errors of all informative branch lengths under the normal distribution model, imposing a constraint of minimum branch length (To et al. 2016). All the time constraints were assigned to nodes with a conservative approach, mostly applying the minimum age/lower bound of the interval time of divergence. The calibration was based on a node of divergence of the Pezizomycotina node dated between 589 and 405 Mya, a Hypocreales node dated between 145.6 and 100.1 Mya, a Glomerellales node with a constrained lower bound of 60.5 Mya, and a fixed Aspergillaceae node at 40.7 Mya (41.2 ± 0.5), following the approach by Díaz-Escandón et al. (2022). The outgroups were set to all taxa belonging to Holomycota. Tips were set to present time (--date-tip 0), and confidence intervals were obtained (--date-ci 100).

We then applied the following two temporal banding approaches to the time-calibrated trees obtained: the Highest Consistency (HC) method of Jønsson et al. (2016) and the Minimal Error (ME) method of Kraichak et al. (2017). Analyses at the taxonomic ranks class and order were conducted on the time-calibrated tree representing the full dataset, whereas the analysis at the sub-class level was performed on a pruned tree including only taxa assigned to currently accepted subclasses (261 of 457 Ascomycota species within Sordariomycetes, Dothideomycetes, Eurotiomycetes, and Lecanoromycetes).

The ME approach proposed by Kraichak et al. (2017) is particularly suitable for refining classifications with more flexible cutoff criteria, as it applies both upper and lower thresholds for acceptable error rather than a single, more conservative score like Jønsson et al. (2016). However, when the conventional 5% error threshold was applied, it resulted in major conflict with the currently accepted classification across all taxonomic ranks (Table 1).

**Table 1.** Conflicts with current class taxonomy and putative major revisions required when implementing the ME approach. In both cases (single cutoff and temporal band with conventional 5% error margin), three major classes would be lumped together since their divergence times lie after the cutoff values (366 Mya)

| **Minimal Error ME method (5% margin error) for classes** |  |  |  |  |
|  | **Date(s) (Mya)** | **Same** | **Lumped** | **Split** |
|---|---|---|---|---|
| Single cutoff | 236.00 | 7 | 4<br>(Leotiomycetes + Sordariomycetes)<br>(Lichino (Candelariomycetes) + Lecanoromycetes) | 1 *<br>(Lichino) |
| Temporal band | 224.2 - 247.8 | 7 | 4<br>(Leotiomycetes + Sordariomycetes)<br>(Lichino (Candelariomycetes) + Lecanoromycetes) | 1 *<br>(Lichino) |

In order to avoid major taxonomic revisions and to determine the split-range margins that best align with current taxonomy, we estimated the Optimal Margin Error (OME) by exploring the error margins starting at 5% and increasing in 1% increments. This approach yielded Optimal Error Margins of 20% for classes and subclasses, and 50% for orders (Supplementary Table S2). The use of distinct error margins among taxonomic ranks is reasonable, as it accounts for the diversity of evolutionary rates and divergence times observed across such a broad dataset (see Discussion) (Kumar et al. 2012).

## Results

### Dataset

Our dataset included genomes of a total of 457 species from Pezizomycotina (Ascomycota; Table 2) and over 500 species used as the outgroup. Applying a threshold of 92% for selecting single-copy sequences present across all species in the dataset yielded 67 shared genes, which were then aligned to create a supermatrix and subsequently used to infer a phylogenomic tree. The concatenated aligned supermatrix comprised 21,494 informative amino acid sites.

**Table 2.** Number of species, orders, families, subclasses, and classes of Pezizomycotina represented in our dataset. The lack of accepted subclasses present in the corresponding class rank is indicated by ‘None’

| **Classes** | **Species (nr)** | **Orders (nr)** | **Families (nr)** | **Subclasses** |
|---|---|---|---|---|
| Orbiliomycetes | 24 | 1 | 1 | n/a |
| Pezizomycetes | 78 | 1 | 12 | n/a |
| Leotiomycetes | 53 | 6 | 25 | n/a |
| Sordariomycetes | 53 | 13 | 24 | Diaporthomycetidae<br>Hypocreomycetidae<br>Sordariomycetidae<br>Xylariomycetidae |
| Arthoniomycetes | 8 | 1 | 3 | n/a |
| Dothideomycetes | 51 | 16 | 27 | Dothideomycetidae<br>Pleosporomycetidae |
| Lichinomycetes (all) | 28 | 9 | 9 | n/a |
| Lecanoromycetes | 114 | 16 | 27 | Acarosporomycetidae<br>Lecanoromycetidae<br>Ostropomycetidae<br>Umbilicariomycetidae |
| Eurotiomycetes | 48 | 6 | 14 | Eurotiomycetidae<br>Chaetothyriomycetidae |
| Total | 457 | 69 | 142 | 12 |

### Phylogenomic analysis

Our analysis revealed that Orbiliomycetes was the earliest diverging lineage in Pezizomycotina (Ascomycota), followed by Pezizomycetes. Higher-level relationships included a well-supported clade of Leotiomycetes and Sordariomycetes as reciprocally monophyletic, followed by a well-supported two clades of Lichinomycetes (former class Geoglossomycetes, followed by Coniocybomycetes+Lichinomycetes). Candelariomycetes (Lichinomycetes) and Lecanoromycetes were retrieved as sister classes. Moreover, another fourth clade of Lichinomycetes (Sareomycetes+Xylonomycetes) diverged before Eurotiomycetes, followed by the sister relationship of Arthoniomycetes+Dothideomycetes (Fig. 1, Supplementary Figure S1).

**Fig. 1.**
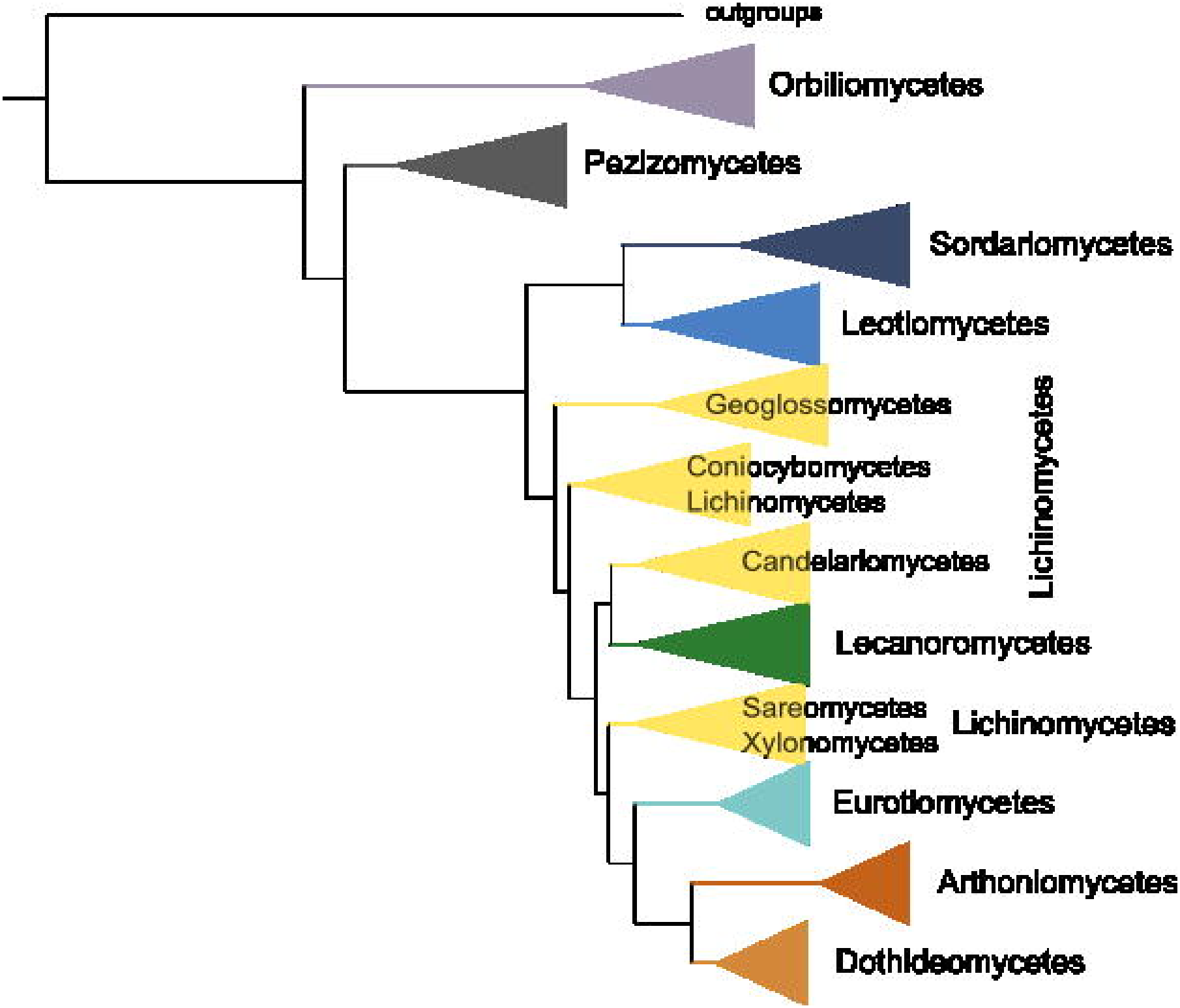
The summarized phylogenetic consensus tree of *Ascomycota* classes based on 67 single-copy orthologous genes of 973 species, reconstructed with IQ-TREE2. The complete phylogenetic tree is depicted in Supplementary Fig. S1

Interestingly, the topology of fungal Ascomycota classes slightly shifts when applying fossil constraints. In particular, the time-calibrated Maximum Likelihood tree presents a soft polytomy that includes Arthoniomycetes, Eurotiomycetes, Dothideomycetes and several clades of Lichinomycetes (Sareomycetes+Xylonomycetes, Coniocybomycetes+Lichinomycetes, and *incertae sedis* taxa) (Fig. 2). Classes Sordariomycetes+Leotiomycetes, and the former Candelariomycetes class (Lichinomycetes) and Lecanoromycetes were still presented as reciprocally monophyletic like the non-dated phylogenetic counterpart (Fig. 2).

**Fig. 2.**
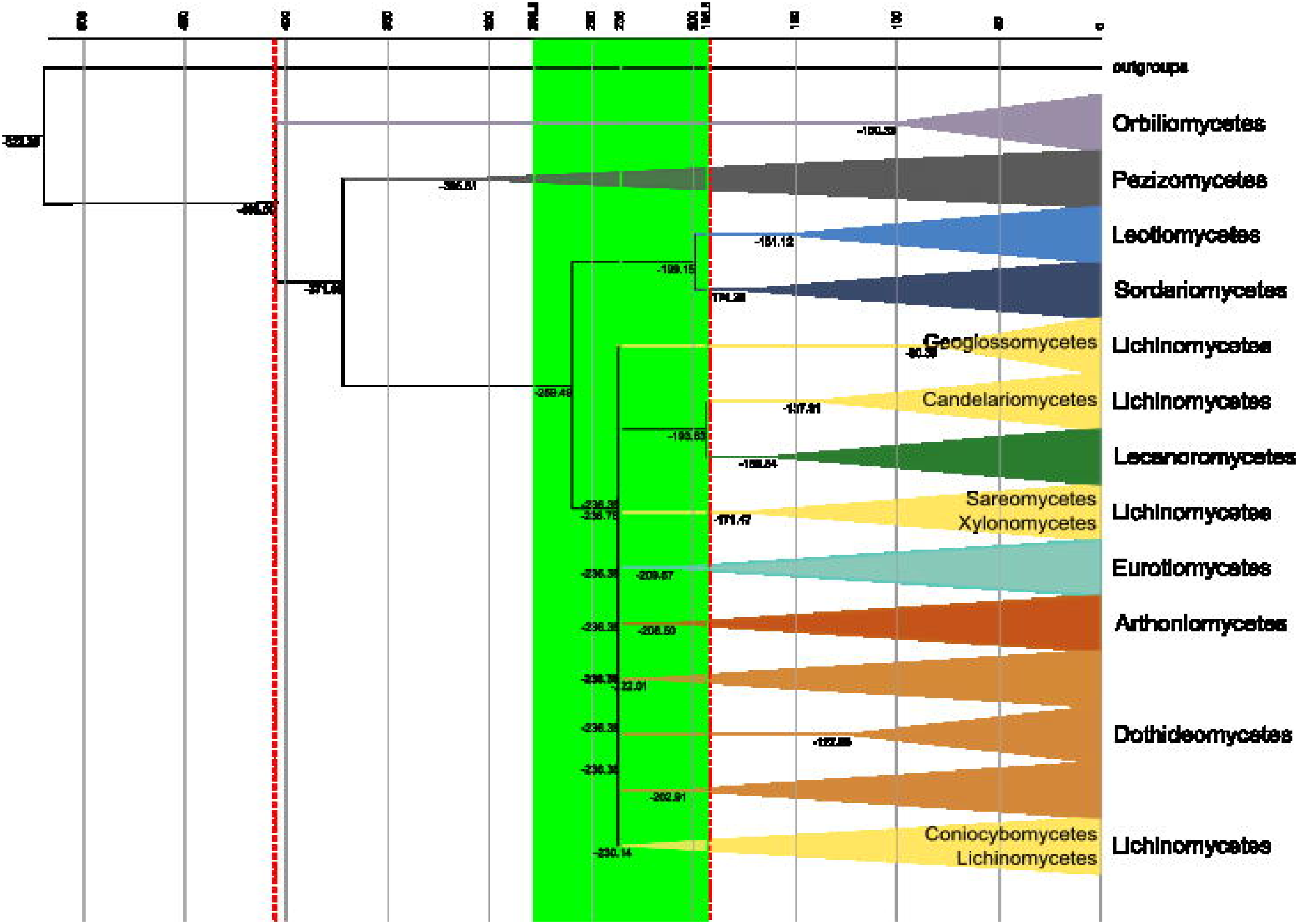
Time-calibrated Maximum Likelihood tree of accepted classes in *Ascomycota*. The estimates of the mean divergence date (in million years ago, Mya) are mentioned around the nodes; the collapsed clades of the outgroups are represented in gray. The red dashed lines show the range for the oldest and earliest divergence dates for classes in Ascomycota (405-193.52 Mya), whereas the green solid ones depict the temporal bands with 0.20 OME

While our phylogenomic tree was mostly congruent with most previously published phylogenies (Blanco et al. 2005; Singh et al. 2013; Divakar et al. 2015; Pasinato and Singh 2025), we noticed one major conflict. In contrast to the class Lichinomycetes as proposed by Díaz-Escandón et al. (2022) - which formed a well-supported monophyletic group sister to Lecanoromycetes and Eurotiomycetes, encompassing the classes Candelariomycetes, Coniocybomycetes, Geoglossomycetes, Lichinomycetes, Sareomycetes, and Xylonomycetes - our study recovered these classes as polyphyletic, consistent with other fungal phylogenetic studies (Goremykin & Donati 2025; Pasinato & Singh 2025).

### Time range divergence and Temporal Banding

A time-calibrated phylogeny was reconstructed using IQ-TREE2. The earliest divergence among *Ascomycota* fungal classes occurred between Orbiliomycetes and the remaining Pezizomycotina, approximately 405 Mya (CI: 483.952 - 405 Mya). Pezizomycetes diverged around 371.88 Mya, followed by the diversification of the remaining Pezizomycotina classes at approximately 259.47 Mya. Sister clades Leotiomycetes and Sordariomycetes diverged at 199.15 Mya, while within remaining Ascomycota classes, we can identify a major divergence event as a polytomy: most classes (including three Lichinomycetes clades, Eurotiomycetes, Dothideomycetes, Arthoniomycetes) diverged around 236 Mya. In particular, Geoglossomycetes (currently placed within Lichinomycetes) diverged at 236.78 Mya and the rest simultaneously at 236.38 Mya. The most recent divergence between sister classes Candelariomycetes (within Lichinomycetes) and Lecanoromycetes was at 193.52 Mya (Table 3; Fig. 2).

**Table 3.** The table highlights the divergence split dates for higher taxonomic ranks classes and subclasses with Confidence Intervals. CI were calculated with option --date-ci 100 in IQTREE. For polyphyletic subclass Sordariomycetidae*, only the most recent split date is shown

|  | **Split** | **Confidence** |  | **Split** | **Confidence** |
| **Classes** | **Date (Mya)** | **Intervals** | **Sub-classes** | **Date (Mya)** | **Intervals** |
|---|---|---|---|---|---|
| Orbiliomycetes | 405 | 483.9 - 405 | n/a |  |  |
| Pezizomycetes | 371.8 | 437.1 - 348.9 | n/a |  |  |
| Lichinomycetes (Geoglosso-) | 236.8 | 278.8 - 218.4 | n/a |  |  |
| Eurotiomycetes | 236.4 | 278.5 - 217.9 | Eurotiomycetidae<br>Chaetothyriomycetidae | 209.57 | 240.6 - 193.6 |
| Lichinomycetes (rest) | 236.4 | 278.5 - 217.9 | n/a |  |  |
| Arthoniomycetes | 236.4 | 278.5 - 217.9 | n/a |  |  |
| Dothideomycetes | 236.4 | 278.5 - 217.9 | Dothideomycetidae<br>Pleosporomycetidae | 236.4 | 278.5 - 217.9 |
| Leotiomycetes | 199.2 | 230.8 -182.3 | n/a |  |  |
| Sordariomycetes | 199.2 | 230.8 -182.3 | Hypocreomycetidae<br>Sordariomycetidae*<br>Diaporthomycetidae<br>Xylariomycetidae | 174.3<br>163.3<br>157.4<br>157.4 | 206.4 - 158.8<br>190.5 - 147.5<br>189.3 - 142.1<br>189.3 - 142.1 |
| Lichinomycetes (Candelario-) | 193.6 | 230.0 - 177.3 | n/a |  |  |
| Lecanoromycetes | 193.6 | 230.0 - 177.3 | Acarosporomycetidae<br>Lecanoromycetidae<br>Ostropomycetidae<br>Umbilicariomycetidae | 158.8<br>152.7<br>152.7<br>152.7 | 186.8 - 142.9<br>137.8 - 179.5<br>137.8 - 179.5<br>137.8 - 179.5 |

As for the subclasses, the earliest diverging subclasses were found to be 236.78 Mya (CI: -278.76 -218.46 Mya), coinciding with the major diversification event during which many *Ascomycota* classes diverged simultaneously. Therefore, this date also highlights the divergence of Pleosporomycetidae (clade I and clade II), Dothideomycetidae (Dothideomycetes), and reciprocally monophyletic subclasses Chaetothyriomycetidae and Eurotiomycetidae (Eurotiomycetes). The most recent split among subclass taxa occurred between Ostropomycetidae, Lecanoromycetidae and Umbelicariomycetidae (Lecanoromycetes) at approximately 152.76 Mya (Fig. 3; Table 3).

**Fig. 3.**
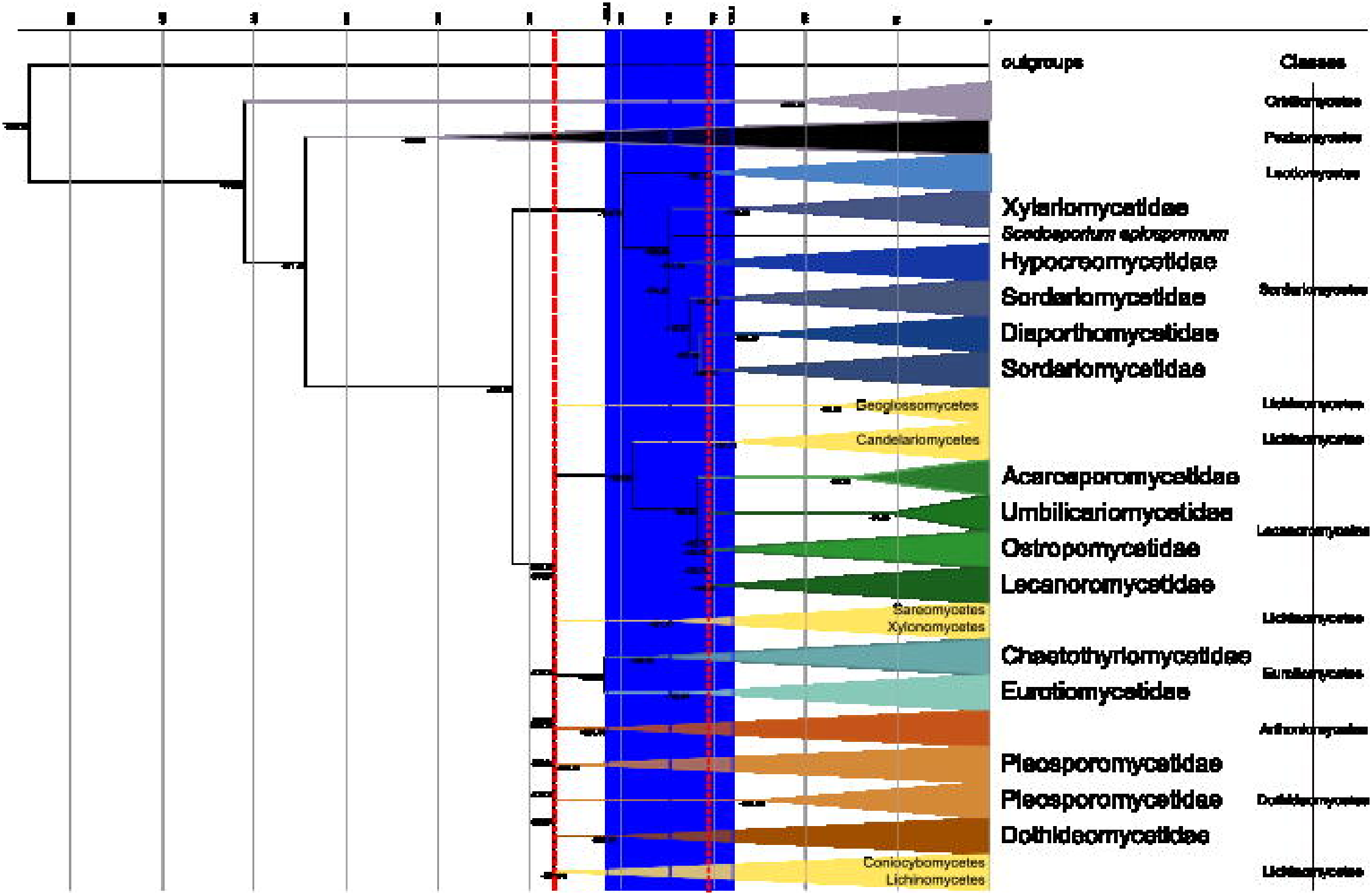
Time-calibrated Maximum Likelihood tree of accepted sub-classes in *Ascomycota*. Classes are listed on the right. The estimates of the divergence date (in million years ago, Mya) are noted around the nodes; the collapsed clades of the outgroups are represented in gray. The red dashed lines show the upper and lower temporal thresholds for sub-class divergence (236.78-152.76 Mya), whereas the blue solid ones depict the temporal bands with OME 0.20 (produced on a pruned dataset of 261 species)

Divergence patterns at the order level are more complex to interpret. The classes Orbiliomycetes, Pezizomycetes, and Arthoniomycetes each contain a single recognized order, Orbiliales, Pezizales, and Arthoniales, respectively. Considering these as putative starting times for order-level divergence, the upper threshold would correspond to the class-level divergent upper cutoff, 405 Mya, and would decrease at 371.88 and 236.38 Mya. This also applies to the pattern of Geoglossomycetes (Lichinomycetes), which diverged at 236.78 Mya. Excluding these unique taxonomic ranks, the earliest divergence among fungal orders occurred with Trypetheliales (Dothideomycetes) estimated at 236.38 Mya (Fig. 4). The most recent divergence split among orders occurred between Baeomycetales and Trapeliales (Lecanoromycetes) at approximately 75.73, closely followed by Thelobolales and Erysiphales (Leotiomycetes) at 78.49 Mya (Fig. 4).

**Fig. 4.**
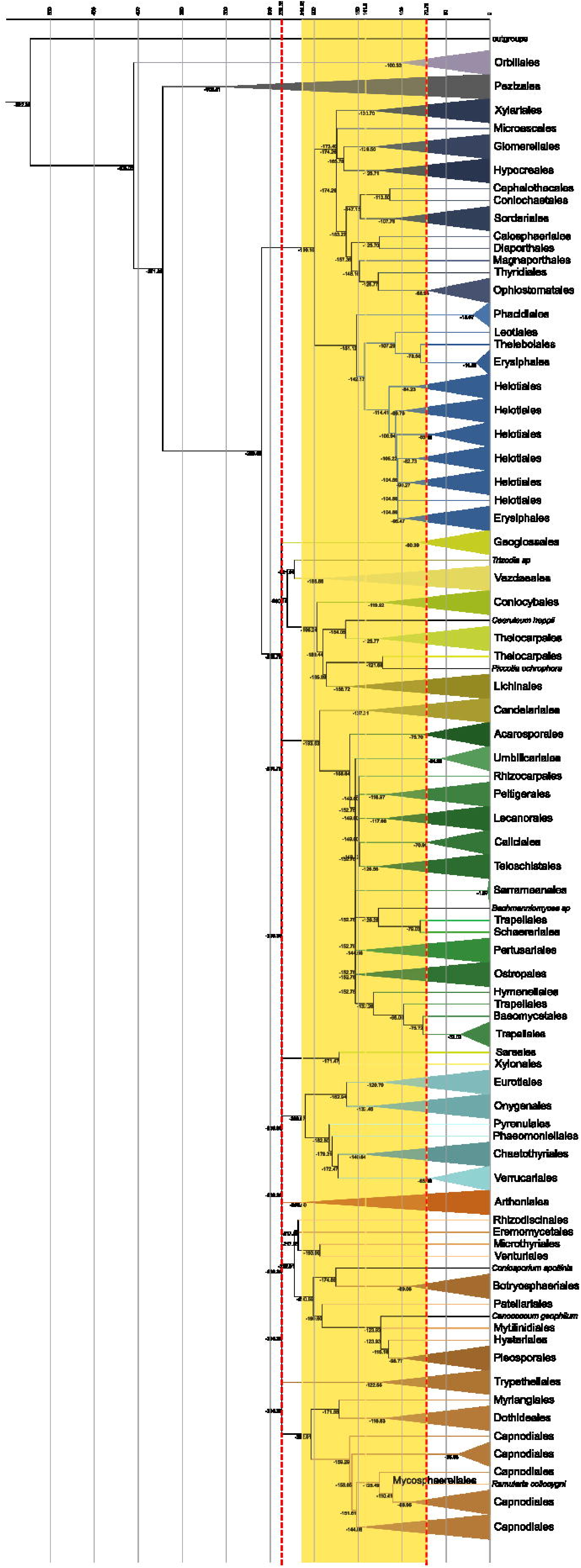
Dated Maximum Likelihood tree of orders in *Ascomycota*. The estimates of the divergence date (in million years ago, Mya) are noted around the nodes; the collapsed clades of the outgroups are represented in gray. The red dashed lines show the four possible upper (see Results) and lower thresholds for order divergence (236.78 - 75.73 Mya), whereas the yellow solid ones show the temporal bands with 0.50 OME

The two temporal banding approaches produced different threshold ages for classes, sub-classes, and orders. The HC method yielded older cutoff points for classes and orders (263.15 and 197.42 Mya, respectively) compared to the ME method (236 and 141.5 Mya), whereas for sub-classes, the HC approach produced a slightly more recent estimate (171.23 vs. 174.00 Mya). In the analysis using the ME method, margins of error of 0.20 for classes and sub-classes and 0.50 for orders produced the best results and were therefore applied to preserve the current taxonomy (Table 4; Supplementary Table S2).

**Table 4.** Threshold dates for HC (single cutoff) and OME (single cutoff and temporal bands). The numbers refer to the number of taxa at that level that would remain the same, be merged together in a monophyletic clade, or need to be split into separate taxa. * Refers to preexisting polyphyly (see Results)

| **Temporal thresholds with HC and OME method** |  |  |  |  |  |
|  |  | Cutoff (Mya) | Same | Lumped | Split |
|---|---|---|---|---|---|
| **Highest Consistency HC** |  |  |  |  |  |
| **1** | **Classes** | 263.15 | 2 | 10 | 1* |
| **2** | **Subclasses** | 171.23 | 9 | 7 | 1* |
| **3** | **Orders** | 197.42 | 16 | 53 | 3* |
| **Optimal Minimal Error method OME** |  |  |  |  |  |
| **1** | **Classes**<br>Single cutoff<br>(0.20 temporal bands) | 236.0<br>188.80 - 283.20 | 6<br>9 | 4<br>0 | 1 *<br>1 |
| **2** | **Subclasses**<br>Single cutoff<br>(0.20 temporal bands) | 174.0<br>139.20 - 208.80 | 7<br>12 | 5<br>0 | 1*<br>1* |
| **3** | **Orders**<br>Single cutoff<br>(0.50 temporal bands) | 141.5<br>70.75 - 212.25 | 46<br>69 | 23<br>0 | 3*<br>3* |

At the class level, the temporal band defined spanned 188.8 - 283.2 Mya, covering 94.4 Mya. For the same dataset at the order level, applying a 0.50 error margin retained the currently accepted orders, corresponding to the temporal range between 70.75 and 212.25 (141.5 Mya) (Fig. 2-4, Table 4). In the pruned dataset used for sub-class level analyses, the error margin of 0.15 corresponded to a temporal band between 139.2 and 208.8 Mya (69.6 My), sufficient to retain the current taxonomy (Fig. 3, Table 4).

Interestingly, when applying different error margins across the three hierarchical levels to reach the Optimal Margin Error (OME), the upper bounds of the temporal bands were close to the single cutoff points obtained with the HC method. However, the HC method appeared less conservative for more recent evolutionary divergences, similarly to the ME method with a conventional 5% cutoff. For instance, they both still suggested that a class-level cutoff at 236 and 263 Mya, respectively, would imply the merging of most Pezizomycotina classes, important lineages generally recognized as distinct (Table 1). This is largely impacted by the soft polytomy of the phylogenetic tree.

The only clades that appear split in the insights of OME with temporal bands are the polyphyletic groups already present in the dated tree. This refers to the complex delimitation of Lichinomycetes and subclass Sordariomycetidae (Sordariomycetidae), for class and subclass-level delimitations, respectively (Table 4).

## Discussion and Conclusion

### The Pezizomycotina classes

All fungal classes in our dataset were recovered as monophyletic, congruent with previously published fungal phylogenies, except for the polyphyly of Lichinomycetes in contrast to that reported by Díaz-Escandón et al. (2022). Within Pezizomycotina, we recovered 10 distinct clades that correspond to the previously recognized classes (see e.g., Wijayawardene et al. 2020). Of these, eight form monophyletic clades, each corresponding to previously described classes, namely Orbiliomycetes, Pezizomycetes, Sordariomycetes, Leotiomycetes, Arthoniomycetes, Eurotiomycetes, Dothideomycetes, and Lecanoromycetes. In contrast, Lichinomycetes, as mentioned above, was recovered as polyphyletic, falling into four distinct sister clades. Among these, Geoglossomycetes diverged earlier than the other Lichinomycetes clades (Fig. 2). The relationships congruent with previous studies are the sister relation of Leotiomycetes and Sordariomycetes, Arthoniomycetes and Dothideomycetes, respectively (Shen et al. 2020; Li et al. 2021; Díaz-Escandón et al. 2022; Pasinato and Singh 2025).

An interesting observation at the class level was the relationship between Orbiliomycetes and Pezizomycetes. Orbiliomycetes and Pezizomycetes are early-diverging lineages within Pezizomycotina. While their inferred relationship varies among studies -ranging from sister clades (Schoch et al. 2009; Teixeira et al. 2017; Shen et al. 2020; Díaz-Escandón et al. 2022) to evolutionarily independent clades (Spatafora et al. 2006; James et al. 2006; Schoch et al. 2009), their status as early-diverging lineages within Pezizomycotina is consistent across all studies, including ours. Specifically, our study supports Orbiliomycetes as the earliest diverging group, sister to the remaining classes of Pezizomycotina, consistent with the findings of James et al. (2006), Schoch et al. (2009), and Spatafora et al. (2006) (Fig. 1).

The placement of Lecanoromycetes as sister to Candelariomycetes, rather than to Eurotiomycetes contrasts with the Eurotiomycetes–Lecanoromycetes sister relationship consistently recovered in recent phylogenomic studies focused on Pezizomycotina (Shen et al. 2020; Díaz-Escandón et al. 2022; Goremykin & Donati 2025). In our study, the inclusion of more than 500 additional taxa of distant fungal lineages (e.g., Taphrinomycotina, Mucoromycota, and Basidiomycota) most likely increased phylogenetic complexity and may have affected the resolution of more recent diversification events within Ascomycota. One possible explanation is long-branch attraction, whereby lineages with elevated substitution rates are erroneously inferred as closely related. Although recent phylogenomic multi-gene studies have suggested a sister relationship between Lecanoromycetes and Eurotiomycetes (Shen et al. 2020; Díaz-Escandón et al. 2022), this relationship has been known in the past to lack strong statistical support and appears sensitive to taxon sampling and analytical framework. For example, Wedin et al. (2005) recovered unstable relationships among lichenized lineages, including Eurotiomycetes, Lichinomycetes and Lecanoromycetes. Similarly, Spatafora et al. (2006) with a five-gene phylogeny retrieved a reciprocally monophyletic relationship between Lecanoromycetes, and former Lichinomycetes and Geoglossomycetes, sister to Eurotiomycetes, a topology broadly consistent with our results. Previous phylogenomic studies underline that evolutionary relationships can be sensitive to marker selection, model choice, and overall dataset composition (Degnan & Rosenberg, 2009). The non-sister placement of Lecanoromycetes and Eurotiomycetes observed here should therefore not be interpreted as a contradiction of prior work, but rather as a highlight of uncertainty surrounding deep diversification events within Pezizomycotina and the potential influence of dataset-specific biases.

Consistent with Chen et al. (2015), Gazis et al. (2016), and Goremykin & Donati (2025) our study does not support the monophyly of Lichinomycetes. In contrast, Díaz-Escandón et al. (2022) found Lichinomycetes to be a monophyletic group, composed of two sister groups corresponding to the same family and subfamily ranks as those that resulted in polyphyletic splits in our tree. Recently, Goremykin & Donati (2025) highlighted that some sequence characteristics of Lichinomycetes described by Díaz-Escandón et al. (2022) might influence tree inference. Their phylogenomic analyses indicate that Geoglossomycetes, Lichinomycetes, and Coniocybomycetes - along with other *incertae sedis* genera*-*are reciprocally positioned as sister clades to Leotiomycetes and Sordariomycetes and are therefore polyphyletic, consistent with our results, but with different evolutionary positioning. Our findings further support those of Goremykin & Donati (2025) and Pasinato & Singh (2025), reinforcing the conclusion that Lichinomycetes is polyphyletic, diverging in four clades representing former classes: Geoglossomycetes, Candelariomycetes, Sareomycetes+Xylonomycetes, and Lichinomycetes+Coniocybomycetes.

### The dated phylogeny needs more accurate fossil calibration

Our estimates of class-level divergence are slightly younger than those of Díaz-Escandón et al. (2022) but fall within the range reported across the molecular clock literature for Ascomycota (Beimforde et al. 2014; Gueidan et al. 2011). The apparent polytomy uniting five major *Ascomycota* classes in the dated tree (236.38 Mya) is explained more as a soft polytomy caused by insufficient phylogenetic signal rather than as evidence of a genuine simultaneous radiation. Moreover, clade distinction is still recovered by the diverse crown ages of each class. In datasets with very broad taxonomic sampling across fungal phyla (973 species spanning multiple phyla), heterogeneity in evolutionary rates is substantially amplified relative to Ascomycota (457 species), and the 67-gene supermatrix provides limited resolution nodes (Degnan & Rosenberg, 2009). For this, future analyses integrating denser genomic sampling of Pezizomycotina combined with additional fossil calibration points for all fungal lineages would be expected to narrow the associated temporal uncertainty.

### Class, Subclass, and Order split ranges and temporal banding in Pezizomycotina

Considering the current phylogenetic classification, the class, sub-class, and order split range in our study for Pezizomycotina is 405 - 193.52 Mya, 236.78 - 152.76, and 236.38 - 75.73 Mya, respectively. For comparison, a recent study inferring the dated phylogeny of Basidiomycota reported the class divergence between 312 and 412 Mya, and order divergences between 102 and 361 Mya (He et al. 2024). The divergence ranges for classes and orders reported in our study, together with those from He et al. (2024) could serve as a guideline to define new taxa at these ranks in most speciose phyla in the kingdom fungi, collectively representing approximately 98% of the fungal diversity. The divergence ranges reported in our study, together with those proposed for Basidiomycota, could be widely implemented to establish a robust, global, and cohesive framework for standardizing higher taxonomic ranks, for a unified and evolutionarily informed classification system.

Previous applications of the ME method within Lecanoromycetes (Divakar et al. 2017; Kraichak et al. 2017, 2018) demonstrated the reliability of temporal bands for proposing taxonomic revision at lower taxonomic ranks, such as genus, family, and order. Comparisons at higher taxonomic levels, however, must be approached with caution, as they are sensitive to dataset composition and methodological differences (Kraichak et al. 2017). In our study, the Highest Consistency (HC) method produced older cutoff points than the single cutoff dates obtained using the Optimal Margin Error (OME) approach (Table 4). This pattern is in line with the findings of Kraichak et al. (2018), where HC yielded older cutoff estimates.

The harmonized temporal approach applied here is unbiased to exact node ages and instead relies on the width of the temporal band intervals to define acceptable windows of classification, accommodating node uncertainty. In our analyses, the results highlight the intrinsic value of broadening the error margin when applying taxonomic revisions at higher ranks. This adjustment is justified because it accounts for longer evolutionary timescales and higher variability in diversification rates across phylogenetic levels, which might create bias in results’ robustness (Kumar et al. 2012). Additionally, it helps prevent disruption of currently accepted and clearly distinct taxa. The OME method (ME with a broader optimal margin of error) that we applied is designed to preserve the currently accepted classification while minimizing major revisions, by adjusting the error margin across taxonomic levels (in our case, 20% for classes and sub-classes, and 50% for orders; Table 4).

A minor issue to take into consideration when applying temporal banding methods is the presence of polyphyletic lineages. Apart from class-level delimitation of Lichinomycetes, which was largely addressed in the previous section, our study also recovered subclass Sordariomycetidae (Sordariomycetes) as polyphyletic. Regarding order level, species *Ramularia collocygni* (ncbitaxon:112498) currently assigned to Mycosphaerellales, was recovered as nested within many polyphyletic clades of Capnodiales (Dothideomycetes).

These results highlight unresolved systematic issues within Sordariomycetes and Dothideomycetes that may affect temporal rank delimitation. We therefore suggest that further studies integrating comprehensive phylogenomic data and taxonomic expertise are needed to reassess the circumscription of subclasses and orders within these groups and to refine their classification.

Our findings indicate that with an appropriately defined error margin and dataset, temporal banding remains a powerful approach for establishing taxonomic boundaries. Presenting temporal band results, along with divergence intervals, provides an effective foundation for improving divergence-time estimates and for integrating more objective criteria with expert taxonomic input.

## Author Contributions

GS, PKD, FDG, and HTL planned and designed the research. Data collection and initial analysis were generated by AP and DC. DC conducted the formal analysis. The first draft of the manuscript was written by DC and GS, and all authors have read, revised, and approved the final versions of the manuscript.

## Acknowledgments and funding

GS was supported by the Italian Ministry of University and Research (project funded by the European Union—Next Generation EU: “PNRR Missione 4 Componente 2, “Dalla ricerca all’impresa”, Investimento 1.4, Progetto CN00000033”). PKD was supported by the project PID2023-147388NB-I00, financed by the MCIN/AEI/10.13039/501100011033/FEDER, UE.

## Data availability

Data analyzed during this study are included in this article and its supplementary information files.

## Declaration of generative AI use

The authors report generative AI was not used in their research or preparation of this manuscript.

**Supplementary Material:**

**Fig. S1.** S1 Phylogenetic consensus tree of *Ascomycota* inferred from 67 single-copy orthologous genes of 973 species, using IQ-TREE2.

**Fig. S2.** S2 Time-calibrated phylogenetic tree of *Ascomycota*. The estimates of the mean divergence date (in million years ago, Mya) are noted near the node.

**Table S1.** List of species used in this study, their current taxonomic organization, and accession numbers.

**Table S2.** Complete assessment of OME (Optimal Margin Error) for classes, subclasses, and orders by exploring the error margins with 1% increments.

