## Supplementary figures and images for "Integrating phylogenomics and temporal approaches to harmonize higher-level classification in *Pezizomycotina* (*Ascomycota*)"

### Supplementary Figure S1

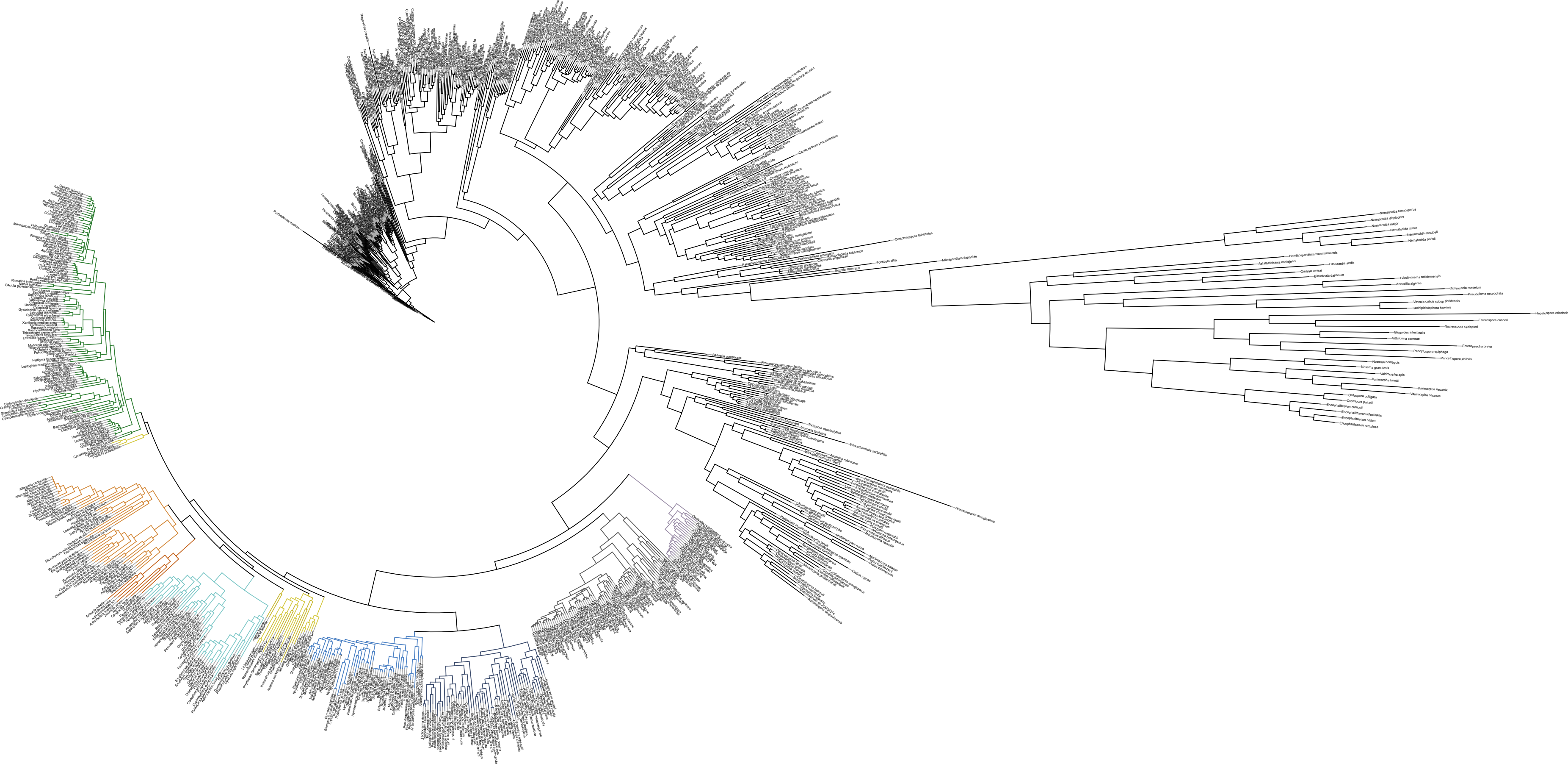

Pyrrhoderma noxium
Thamnocephalis sphaerospora
Syncephalis fuscata
Syncephalis plumigaleata
Syncephalis pseudoplumigaleata
Basidiobolus meristosporus
Neoconidiobolus thromboides
Conidiobolus coronatus
Smittium angustum
Dimargaris xerosporica
Dimargaris verticillata
Tieghemiomyces parasiticus
Dimargaris cristalligena
Dispira simplex
Dispira parvispora
Ramicandelaber brevisporus
Furculomyces boomerangus
Smittium megazygosporum
Smittium simulii
Mycoemilia scoparia
Linderina pennispora
Dipsacomyces acuminosporus
Martensiomyces pterosporus
Coemansia spiralis
Coemansia umbellata
Coemansia mojavensis
Coemansia reversa
Coemansia nantahalensis
Coemansia javaensis
Kickxella alabastrina
Coemansia interrupta
Coemansia asiatica
Coemansia thaxteri
Coemansia aciculifera
Coemansia pectinata
Coemansia linderi
Gonapodya prolifera
Hyaloraphidium curvatum
Piromyces finnis
Anaeromyces robustus
Neocallimastix californiae
Neocallimastix lanati
Caulochytrium protostelioides
Synchytrium endobioticum
Synchytrium microbalum
Cladochytrium replicatum
Quaeritorhiza haematococci
Clydaea vesicula
Lobulomyces angularis
Polychytrium aggregatum
Irineochytrium annulatum
Phlyctochytrium bullatum
Phlyctochytrium planicorne
Dinochytrium kinnereticum
Chytridium lagenaria
Zopfochytrium polystomum
Cladochytrium tenue
Chytriomyces confervae
Chytriomyces hyalinus
Entophlyctis luteolus
Physocladia obscura
Obelidium mucronatum
Rhizoclosmatium hyalinum
Rhizoclosmatium globosum
Gorgonomyces haynaldii
Globomyces pollinis-pini
Boothiomyces macroporosus
Entophlyctis helioformis
Polyrhizophydium stewartii
Batrachochytrium salamandrivorans
Batrachochytrium dendrobatidis
Blyttiomyces helicus
Rhizophlyctis rosea
Borealophlyctis nickersoniae
Gaertneriomyces semiglobifer
Spizellomyces punctatus
Phlyctochytrium arcticum
Fimicolochytrium jonesii
Thoreauomyces humboldtii
Powellomyces hirtus
Geranomyces variabilis
Geranomyces michiganensis
Paraphysoderma sedebokerense
Coelomomyces lativittatus
Blastocladiella emersonii
Blastocladiella britannica
Catenaria anguillulae
Allomyces javanicus
Allomyces macrogynus
Allomyces arbusculus
Fonticula alba
Rozella allomycis
Mitosporidium daphniae
Nematocida homosporus
Nematocida displodere
Nematocida major
Nematocida minor
Nematocida ausubeli
Nematocida parisii
Hamiltosporidium tvaerminnensis
Astathelohania contejeani
Edhazardia aedis
Gurleya vavrai
Binucleata daphniae
Tubulinosema ratisbonensis
Anncaliia algerae
Dictyocoela roeselum
Pseudoloma neurophilia
Vavraia culicis subsp floridensis
Trachipleistophora hominis
Hepatospora eriocheir
Enterospora canceri
Nucleospora cyclopteri
Glugoides intestinalis
Vittaforma corneae
Enteropsectra breve
Pancytospora epiphaga
Pancytospora philotis
Nosema bombycis
Nosema granulosis
Vairimorpha apis
Vairimorpha bombi
Vairimorpha necatrix
Vairimorpha ceranae
Ordospora colligata
Ordospora pajunii
Encephalitozoon cuniculi
Encephalitozoon intestinalis
Encephalitozoon hellem
Encephalitozoon romaleae
Saitoella complicata
Protomyces lactucae-debilis
Schizosaccharomyces japonicus
Schizosaccharomyces osmophilus
Schizosaccharomyces octosporus
Pneumocystis carinii
Pneumocystis murina
Pneumocystis wakefieldiae
Pneumocystis canis
Pneumocystis oryctolagi
Pneumocystis macacae
Pneumocystis jirovecii
Dipodascopsis tothii
Lipomyces japonicus
Limtongia smithiae
Lipomyces oligophaga
Myxozyma melibiosi
Kockiozyma suomiensis
Lipomyces arxii
Lipomyces tetrasporus
Lipomyces kononenkoae
Lipomyces chichibuensis
Lipomyces doorenjongii
Lipomyces mesembrius
Tortispora caseinolytica
Nadsonia fulvescens
Yarrowia lipolytica
Wickerhamiella sorbophila
Sugiyamaella lignohabitans
Magnusiomyces paraingens
Geotrichum reessii
Geotrichum candidum
Geotrichum bryndzae
Ascoidea rubescens
Cyberlindnera jadinii
Wickerhamomyces ciferrii
Hanseniaspora menglaensis
Hanseniaspora osmophila
Kluyveromyces marxianus
Kluyveromyces lactis
Eremothecium cymbalariae
Eremothecium sinecaudum
Lachancea thermotolerans
Vanderwaltozyma polyspora
Tetrapisispora phaffii
Zygotorulaspora mrakii
Zygosaccharomyces rouxii
Saccharomyces kudriavzevii
Saccharomyces mikatae
Saccharomyces cerevisiae
Naumovozyma castellii
Huiozyma naganishii
Arxiozyma heterogenica
Kazachstania africana
Maudiozyma barnettii
Komagataella phaffii
Kuraishia capsulata
Ogataea parapolymorpha
Ogataea angusta
Brettanomyces nanus
Martiniozyma asiatica
Pichia kudriavzevii
Pichia inconspicua
Babjeviella inositovora
Diutina rugosa
Yamadazyma tenuis
Scheffersomyces spartinae
Priceomyces carsonii
Spathaspora passalidarum
Candida albicans
Candida dubliniensis
Lodderomyces elongisporus
Candida jiufengensis
Candida metapsilosis
Meyerozyma guilliermondii
Debaryomyces fabryi
Debaryomyces tyrocola
Debaryomyces hansenii
Hyphopichia burtonii
Candidozyma haemuli
Sungouiella intermedia
Clavispora lusitaniae
Metschnikowia sp JCM33374
Australozyma saopauloensis
Dactylella cylindrospora
Drechslerella stenobrocha
Drechslerella coelobrocha
Drechslerella dactyloides
Drechslerella brochopaga
Fusarium falciforme
Ascodesmis sphaerospora
Fusarium fujikuroi
Fusarium graminearum
Emericellopsis atlantica
Akanthomyces muscarius
Cordyceps fumosorosea
Cordyceps militaris
Drechmeria coniospora
Pochonia chlamydosporia
Ustilaginoidea virens
Trichoderma reesei
Trichoderma breve
Trichoderma virens
Allantophomopsis lycopodina
Allantophomopsis cytisporea
Apiotaromyces nothofagi
Antarctomyces pellizariae
Pseudogymnoascus destructans
Pseudogymnoascus pannorum
Pseudogymnoascus verrucosus
Pezicula radicicola
Pezicula neosporulosa
Pseudofabraea citricarpa
Coleophoma cylindrospora
Chlorociboria aeruginascens
Clarireedia homoeocarpa
Monilinia aucupariae
Monilinia laxa
Monilinia fructigena
Sclerotinia trifoliorum
Sclerotinia sclerotiorum
Botrytis aclada
Botrytis porri
Botrytis fragariae
Botrytis byssoidea
Botryotinia globosa
Amorphotheca resinae
Oidiodendron maius
Lachnellula hyalina
Lachnellula infestans
Gremmenia infestans
Hymenoscyphus varicosporioides
Halenospora varia
Venustampulla echinocandica
Glarea lozoyensis
Hymenoscyphus herbarum
Ascocoryne sarcoides
Podosphaera xanthii
Podosphaera fusca
Erysiphe necator
Blumeria graminis triticale
Blumeria graminis
Rhizoscyphus ericae
Hyaloscypha hepaticicola
Hyaloscypha variabilis
Hyaloscypha bicolor
Hyaloscypha finlandica
Mollisia scopiformis
Acephala macrosclerotiorum
Margaritispora aquatica
Articulospora tetracladia
Marssonina coronariae
Drepanopeziza brunnea
Blumeriella jaapii
Cadophora malorum
Rhynchosporium agropyri
Rhexocercosporidium sp
Sabuloglossum arenarium
Trichoglossum hirsutum
Geoglossum umbratile
Geoglossum simile
Gutinoglossum americanum
Geoglossum glabrum
Trizodia sp
Vezdaea acicularis
Vezdaea aestivalis
Sclerophora amabilis
Chaenotheca gracillima
Sclerophora sanguinea
Caeruleum heppii
Thelocarpon impressellum
Thelocarpon superellum
Sarcosagium campestre
Piccolia ochrophora
Phylliscum demangeonii
Peltula sp
Watsoniomyces obsoletus
Lichina confinis
Lichina pygmaea
Sarea resinae
Xylona heveae
Pyrenula aspistea
Phaeomoniella chlamydospora
Dermatocarpon miniatum
Endocarpon pusillum
Arthrocladium fulminans
Phialophora attinorum
Cyphellophora europaea
Exophiala mesophila
Cladophialophora psammophila
Phialophora tarda
Phialophora macrospora
Capronia epimyces
Capronia coronata
Exophiala sideris
Exophiala viscosa
Exophiala oligosperma
Exophiala xenobiotica
Arthroderma uncinatum
Trichophyton rubrum
Microsporum canis
Ophidiomyces ophidiicola
Uncinocarpus reesii
Coccidioides immitis
Coccidioides posadasii
Polytolypa hystricis
Helicocarpus griseus
Paracoccidioides brasiliensis
Paracoccidioides lutzii
Emergomyces orientalis
Blastomyces dermatitidis
Histoplasma mississippiense
Histoplasma capsulatum
Elaphomyces muricatus
Talaromyces marneffei
Rasamsonia emersonii
Paecilomyces niveus
Paecilomyces lecythidis
Paecilomyces variotii
Penicilliopsis zonata
Aspergillus fumigatus
Aspergillus oryzae
Aspergillus puulaauensis
Aspergillus nidulans
Monascus purpureus
Penicillium limorum
Penicillium angulare
Penicillium subrubescens
Penicillium oxalicum
Chrysothrix sp
Opegrapha moroziana
Alyxoria varia
Zwackhia viridis
Arthothelium ruanum
Arthoniomycetes sp
Arthonia susa
Arthonia rubella
Bogoriella megaspora
Bathelium albidoporum
Astrothelium macrocarpum
Astrothelium subdiscretum
Viridothelium virens
Trypethelium eluteriae
Elsinoe australis
Delphinella strobiligena
Aureobasidium pullulans
Aureobasidium subglaciale
Leptoxyphium fumago
Cladosporium austrohemisphaericum
Cladosporium cladosporioides
Dissoconium aciculare
Ramularia collocygni
Fulvia fulva
Zasmidium cellare
Saxophila tyrrhenica
Neohortaea acidophila
Baudoinia panamericana
Recurvomyces mirabilis
Rhizodiscina lignyota
Eremomyces bilateralis
Microthyrium microscopicum
Venturia effusa
Coniosporium apollinis
Aplosporella prunicola
Botryosphaeria dothidea
Diplodia corticola
Lasiodiplodia theobromae
Patellaria atrata
Cenococcum geophilum
Mytilinidion resinicola
Hysterium pulicare
Westerdykella ornata
Corynespora cassiicola
Darksidea alpha
Trematosphaeria pertusa
Boeremia exigua
Didymella exigua
Didymella glomerata
Cucurbitaria berberidis
Bipolaris victoria
Alternaria burnsii
Alternaria alternata
Alternaria ethzedia
Alternaria arbusti
Alternaria infectoria
Alternaria triticimaculans
Alternaria viburni
Alternaria conjuncta
Pycnora praestabilis
Candelaria pacifica
Candelina mexicana
Candelina submexicana
Acarospora socialis
Pleopsidium flavum
Umbilicaria hispanica
Umbilicaria pustulata
Umbilicaria deusta
Umbilicaria muhlenbergii
Umbilicaria phaea
Umbilicaria spodochroa
Umbilicaria vellea
Umbilicaria freyi
Umbilicaria grisea
Loxospora cismonica
Loxospora ochrophaea
Bachmanniomyces sp
Lignoscripta atroalba
Schaereria dolodes
Varicellaria rhodocarpa
Agyrium rufum
Dibaeis baeomyces
Icmadophila ericetorum
Stictis urceolata
Cyanodermella asteris
Gomphillus americanus
Gomphillus calycioides
Thelotrema lepadinum
Graphis scripta
Diploschistes diacapsis
Ionaspis alba
Trapelia coarctata
Ptychographa xylographoides
Xylographa trunciseda
Xylographa bjoerkii
Xylographa soralifera
Xylographa opegraphella
Xylographa carneopallida
Xylographa vitiligo
Xylographa parallela
Xylographa pallens
Toensbergia leucococca
Leptogium austroamericanum
Pectenia plumbea
Peltigera leucophlebia
Lobaria immixta
Sticta canariensis
Pseudocyphellaria aurata
Physciella chloantha
Heterodermia speciosa
Mobergia calculiformis
Physcia biziana
Physcia stellaris
Letrouitia transgressa
Teloschistes flavicans
Teloschistes peruensis
Xanthomendoza fulva
Rusavskia elegans
Xanthoria parietina
Xanthoria mediterranea
Xanthoria aureola
Xanthoria steineri
Gyalolechia ehrenbergii
Letrouitia leprolyta
Gyalolechia flavorubescens
Caloplaca ligustica
Usnochroma carphineum
Caloplaca aetnensis
Variospora aurantia
Caloplaca aegaea
Seirophora lacunosa
Seirophora villosa
Mycoblastus sanguinarius
Bacidia gigantensis
Niebla homalea
Ramalina intermedia
Puttea exsequens
Stereocaulon alpinum
Lepraria neglecta
Lepraria finkii
Cladonia grayi
Cladonia squamosa
Cladonia rangiferina
Cladonia borealis
Cladonia macilenta
Cladonia metacorallifera
Gypsoplaca macrophylla
Bryoria fremontii
Alectoria sarmentosa
Alectoria fallacina
Melanelixia glabra
Parmelia saxatilis
Canoparmelia texana
Flavoparmelia citrinescens
Parmelia tiliacea
Bulbothrix africana
Menegazzia cincinnata
Bulbothrix sensibilis
Omphalora arizonica
Letharia lupina
Letharia columbiana
Imshaugia aleurites
Platismatia glauca
Cornicularia normoerica
Usnea hakonensis
Usnea strigosa
Hypogymnia subphysodes
Pseudevernia furfuracea
Arctoparmelia centrifuga
Evernia prunastri
Melanelia stygia
Flavocetraria cucullata
Kaernefeltia merrillii
Cetraria commixta
Vulpicida juniperinus
Cetraria islandica

### Supplementary Figure S2

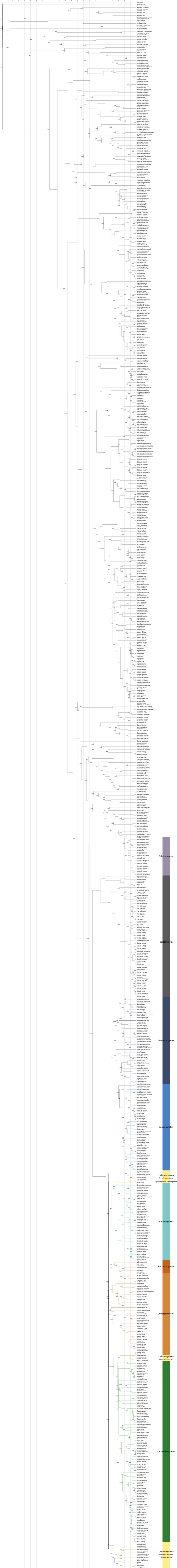

400
350
300
250
200
150
100
50
0
Fonticula alba
Rozella allomycis
Mitosporidium daphniae
Nematocida homosporus
Nematocida displodere
Nematocida major
Nematocida minor
Nematocida ausubeli
Nematocida parisii
Hamiltosporidium tvaerminnensis
Astathelohania contejeani
Edhazardia aedis
Gurleya vavrai
Binucleata daphniae
Tubulinosema ratisbonensis
Anncaliia algerae
Dictyocoela roeselum
Pseudoloma neurophilia
Vavraia culicis subsp floridensis
Trachipleistophora hominis
Hepatospora eriocheir
Enterospora canceri
Nucleospora cyclopteri
Glugoides intestinalis
Vittaforma corneae
Enteropsectra breve
Pancytospora epiphaga
Pancytospora philotis
Nosema bombycis
Nosema granulosis
Vairimorpha apis
Vairimorpha bombi
Vairimorpha necatrix
Vairimorpha ceranae
Ordospora colligata
Ordospora pajunii
Encephalitozoon cuniculi
Encephalitozoon intestinalis
Encephalitozoon hellem
Encephalitozoon romaleae
Paraphysoderma sedebokerense
Coelomomyces lativittatus
Blastocladiella emersonii
Blastocladiella britannica
Catenaria anguillulae
Allomyces javanicus
Allomyces macrogynus
Allomyces arbusculus
Gonapodya prolifera
Hyaloraphidium curvatum
Piromyces finnis
Anaeromyces robustus
Neocallimastix californiae
Neocallimastix lanati
Caulochytrium protostelioides
Synchytrium endobioticum
Synchytrium microbalum
Cladochytrium replicatum
Quaeritorhiza haematococci
Clydaea vesicula
Lobulomyces angularis
Polychytrium aggregatum
Irineochytrium annulatum
Phlyctochytrium bullatum
Phlyctochytrium planicorne
Dinochytrium kinnereticum
Chytridium lagenaria
Zopfochytrium polystomum
Cladochytrium tenue
Chytriomyces confervae
Chytriomyces hyalinus
Entophlyctis luteolus
Physocladia obscura
Obelidium mucronatum
Rhizoclosmatium hyalinum
Rhizoclosmatium globosum
Gorgonomyces haynaldii
Globomyces pollinis-pini
Boothiomyces macroporosus
Entophlyctis helioformis
Polyrhizophydium stewartii
Batrachochytrium salamandrivorans
Batrachochytrium dendrobatidis
Blyttiomyces helicus
Rhizophlyctis rosea
Borealophlyctis nickersoniae
Gaertneriomyces semiglobifer
Spizellomyces punctatus
Phlyctochytrium arcticum
Fimicolochytrium jonesii
Thoreauomyces humboldtii
Powellomyces hirtus
Geranomyces variabilis
Geranomyces michiganensis
Piptocephalis cylindrospora
Piptocephalis tieghemiana
Thamnocephalis sphaerospora
Syncephalis fuscata
Syncephalis plumigaleata
Syncephalis pseudoplumigaleata
Basidiobolus meristosporus
Neoconidiobolus thromboides
Conidiobolus coronatus
Smittium angustum
Dimargaris xerosporica
Dimargaris verticillata
Tieghemiomyces parasiticus
Dimargaris cristalligena
Dispira simplex
Dispira parvispora
Ramicandelaber brevisporus
Furculomyces boomerangus
Smittium megazygosporum
Smittium simulii
Mycoemilia scoparia
Linderina pennispora
Dipsacomyces acuminosporus
Martensiomyces pterosporus
Coemansia spiralis
Coemansia umbellata
Coemansia mojavensis
Coemansia reversa
Coemansia nantahalensis
Coemansia javaensis
Kickxella alabastrina
Coemansia interrupta
Coemansia asiatica
Coemansia thaxteri
Coemansia aciculifera
Coemansia pectinata
Coemansia linderi
Paraglomus brasilianum
Paraglomus occultum
Geosiphon pyriformis
Ambispora gerdemannii
Ambispora leptoticha
Rhizophagus cerebriforme
Rhizophagus diaphanus
Rhizophagus irregularis
Funneliformis geosporum
Funneliformis caledonium
Funneliformis mosseae
Acaulospora colombiana
Diversispora eburnea
Diversispora epigaea
Scutellospora calospora
Racocetra fulgida
Cetraspora pellucida
Dentiscutata erythropus
Gigaspora margarita
Gigaspora rosea
Actinomortierella wolfii
Actinomortierella ambigua
Lunasporangiospora selenospora
Lobosporangium transversale
Entomortierella beljakovae
Entomortierella lignicola
Entomortierella chlamydospora
Dissophora ornata
Dissophora globulifera
Modicella reniformis
Gamsiella multidivaricata
Linnemannia zychae
Linnemannia exigua
Haplosporangium gracile
Mortierella hygrophila
Gryganskiella cystojenkinii
Podila epigama
Haplosporangium bisporale
Podila verticillata
Podila horticola
Podila clonocystis
Podila minutissima
Calcarisporiella thermophila
Jimgerdemannia flammicorona
Bifiguratus adelaidae
Umbelopsis isabellina
Umbelopsis ramanniana
Umbelopsis vinacea
Syncephalastrum racemosum
Rhizomucor pusillus
Dichotomocladium elegans
Lichtheimia hyalospora
Lichtheimia ornata
Zychaea mexicana
Phascolomyces articulosus
Circinella umbellata
Circinella minor
Radiomyces spectabilis
Apophysomyces ossiformis
Phycomyces blakesleeanus
Spinellus fusiger
Gongronella butleri
Hesseltinella vesiculosa
Cunninghamella echinulata
Halteromyces radiatus
Absidia glauca
Chlamydoabsidia padenii
Backusella circina
Pilobolus umbonatus
Rhizopus azygosporus
Rhizopus microsporus
Rhizopus delemar
Sporodiniella umbellata
Mycotypha africana
Benjaminiella poitrasii
Cokeromyces recurvatus
Gilbertella persicaria
Blakeslea trispora
Choanephora cucurbitarum
Mucor piriformis
Mucor saturninus
Pilaira anomala
Helicostylum pulchrum
Thamnidium elegans
Mucor plumbeus
Parasitella parasitica
Mucor lusitanicus
Mucor ambiguus
Mucor velutinosus
Rhodotorula toruloides
Puccinia triticina
Cronartium quercuum
Melampsora larici populina
Melampsora americana
Malassezia furfur
Thecaphora thlaspeos
Fereydounia khargensis
Moesziomyces antarcticus
Moesziomyces globuligerus
Ustilago hordei
Kalmanozyma brasiliensis
Pseudozyma hubeiensis
Mycosarcoma maydis
Anthracocystis panici
Sporisorium graminicola
Sporisorium scitamineum
Wallemia mellicola
Wallemia hederae
Wallemia ichthyophaga
Krasilnikovozyma curviuscula
Cystofilobasidium capitatum
Cystofilobasidium ferigula
Cystofilobasidium bisporidii
Cystofilobasidium macerans
Mrakia aquatica
Mrakia hoshinonis
Mrakia frigida
Mrakia gelida
Mrakia psychrophila
Mrakia blollopis
Goffeauzyma gilvescens
Filobasidium uniguttulatum
Filobasidium wieringae
Filobasidium globisporum
Filobasidium floriforme
Filobasidium elegans
Naganishia cerealis
Naganishia randhawae
Naganishia vaughanmartiniae
Naganishia friedmannii
Naganishia onofrii
Naganishia diffluens
Naganishia liquefaciens
Naganishia adeliensis
Naganishia vishniacii
Naganishia antarctica
Naganishia uzbekistanensis
Naganishia kalamii
Naganishia albida
Holtermanniella nyarrowii
Holtermannia corniformis
Vanrija albida
Vanrija humicola
Trichosporon asahii
Cutaneotrichosporon curvatum
Cutaneotrichosporon cyanovorans
Cutaneotrichosporon daszewskae
Cutaneotrichosporon mucoides
Cutaneotrichosporon dermatis
Cutaneotrichosporon oleaginosum
Cutaneotrichosporon cutaneum
Cutaneotrichosporon cavernicola
Cutaneotrichosporon spelunceum
Apiotrichum gamsii
Apiotrichum porosum
Apiotrichum siamense
Apiotrichum brassicae
Apiotrichum domesticum
Apiotrichum montevideense
Apiotrichum veenhuisii
Apiotrichum mycotoxinovorans
Apiotrichum gracile
Apiotrichum cacaoliposimilis
Apiotrichum akiyoshidainum
Apiotrichum laibachii
Tremella mesenterica
Dioszegia hungarica
Saitozyma podzolica
Naematelia aurantialba
Naematelia encephala
Kockovaella imperatae
Bullera alba
Papiliotrema flavescens
Papiliotrema laurentii
Cryptococcus depauperatus
Cryptococcus wingfieldii
Cryptococcus floricola
Cryptococcus deuterogattii
Cryptococcus tetragattii
Cryptococcus gattii
Cryptococcus decagattii
Cryptococcus bacillisporus
Kwoniella shandongensis
Kwoniella newhampshirensis
Kwoniella heveanensis
Kwoniella shivajii
Kwoniella dendrophila
Kwoniella dejecticola
Kwoniella pini
Kwoniella bestiolae
Kwoniella mangrovensis
Kwoniella botswanensis
Kwoniella europaea
Rhizoctonia solani
Cantharellus anzutake
Sistotrema muscicola
Tulasnella helicospora
Tulasnella inquilina
Tulasnella irregularis
Tulasnella calospora
Sebacina vermifera
Serendipita indica
Gautieria morchelliformis
Kurtia argillacea
Pleurotus cornucopiae
Sanghuangporus sanghuang
Heterobasidion irregulare
Stereum hirsutum
Abortiporus biennis
Artomyces pyxidatus
Lactarius deliciosus
Multifurca ochricompacta
Russula dissimulans
Russula brevipes
Russula emetica
Russula vinacea
Russula ochroleuca
Thelephora terrestris
Thelephora ganbajun
Pyrrhoderma noxium
Irpex rosettiformis
Phanerochaete sordida
Amylocystis lapponica
Neolentinus lepideus
Panus rudis
Dichomitus squalens
Ganoderma sinense
Trametes polyzona
Trametes sanguinea
Trametes cinnabarina
Cerrena zonata
Sparassis crispa
Steccherinum ochraceum
Laetiporus sulphureus
Fomitopsis betulina
Fibroporia radiculosa
Postia placenta
Punctularia strigosozonata
Peniophora sp.
Gloeophyllum trabeum
Schizophyllum commune
Mycena floridula
Lentinula edodes
Mycena sanguinolenta
Mycena capillaripes
Clitocybe gibba
Tricholoma matsutake
Tricholoma populinum
Laccaria amethystina
Inosperma lanatodiscum
Psilocybe cubensis
Cortinarius abnormis
Phlegmacium glaucopus
Cortinarius archeri
Cortinarius saniosus
Cortinarius austrovenetus
Coprinopsis cinerea
Leucoagaricus gonglylophorus
Agaricus bisporus
Amanita thiersii
Amanita inopinata
Amanita polypyramis
Amanita rubescens
Amanita phalloides
Piloderma sphaerosporum
Piloderma byssinum
Piloderma olivaceum
Coniophora puteana
Rhizopogon truncatus
Rhizopogon vinicolor
Rhizopohon vulgar
Truncocolumella citrina
Suillus paluster
Suillus ampliporus
Suillus bovinus
Suillus discolor
Suillus fuscotomentosus
Suillus luteus
Suillus placidus
Suillus decipiens
Suillus spraguei
Suillus cothurnatus
Suillus americanus
Suillus subalutaceus
Scleroderma yunnanense
Pisolithus capsulifer
Pisolithus tinctorius
Pisolithus orientalis
Pisolithus marmoratus
Pisolithus albus
Pisolithus tympanobaculus
Pisolithus thermaeus
Pisolithus croceorrhizus
Melanogaster broomeianus
Gyrodon lividus
Paragyrodon sphaerosporus
Chalciporus piperatus
Chiua virens
Lanmaoa asiatica
Butyriboletus roseoflavus
Tylopilus felleus
Boletus reticuloceps
Boletus edulis
Xerocomellus pruinatus
Boletus coccyginus
Xerocomus badius
Saitoella complicata
Protomyces lactucae-debilis
Schizosaccharomyces japonicus
Schizosaccharomyces osmophilus
Schizosaccharomyces octosporus
Pneumocystis carinii
Pneumocystis murina
Pneumocystis wakefieldiae
Pneumocystis canis
Pneumocystis oryctolagi
Pneumocystis macacae
Pneumocystis jirovecii
Dipodascopsis tothii
Lipomyces japonicus
Limtongia smithiae
Lipomyces oligophaga
Myxozyma melibiosi
Kockiozyma suomiensis
Lipomyces arxii
Lipomyces tetrasporus
Lipomyces kononenkoae
Lipomyces chichibuensis
Lipomyces doorenjongii
Lipomyces mesembrius
Tortispora caseinolytica
Nadsonia fulvescens
Yarrowia lipolytica
Wickerhamiella sorbophila
Sugiyamaella lignohabitans
Magnusiomyces paraingens
Geotrichum reessii
Geotrichum candidum
Geotrichum bryndzae
Ascoidea rubescens
Cyberlindnera jadinii
Wickerhamomyces ciferrii
Hanseniaspora menglaensis
Hanseniaspora osmophila
Kluyveromyces marxianus
Kluyveromyces lactis
Eremothecium cymbalariae
Eremothecium sinecaudum
Lachancea thermotolerans
Vanderwaltozyma polyspora
Tetrapisispora phaffii
Zygotorulaspora mrakii
Zygosaccharomyces rouxii
Saccharomyces kudriavzevii
Saccharomyces mikatae
Saccharomyces cerevisiae
Naumovozyma castellii
Huiozyma naganishii
Arxiozyma heterogenica
Kazachstania africana
Maudiozyma barnettii
Komagataella phaffii
Kuraishia capsulata
Ogataea parapolymorpha
Ogataea angusta
Brettanomyces nanus
Martiniozyma asiatica
Pichia kudriavzevii
Pichia inconspicua
Babjeviella inositovora
Yamadazyma tenuis
Scheffersomyces spartinae
Priceomyces carsonii
Diutina rugosa
Spathaspora passalidarum
Candida albicans
Candida dubliniensis
Lodderomyces elongisporus
Candida jiufengensis
Candida metapsilosis
Meyerozyma guilliermondii
Debaryomyces fabryi
Debaryomyces tyrocola
Debaryomyces hansenii
Hyphopichia burtonii
Candidozyma haemuli
Sungouiella intermedia
Clavispora lusitaniae
Metschnikowia sp JCM33374
Australozyma saopauloensis
Orbiliomycetes
Dactylella cylindrospora
Drechslerella stenobrocha
Drechslerella coelobrocha
Drechslerella dactyloides
Drechslerella brochopaga
Orbilia brochopaga
Dactylellina cionopaga
Dactylellina parvicollis
Orbilia quercus
Dactylellina haptotyla
Dactylellina leptospora
Arthrobotrys entomopaga
Orbilia ellipsospora
Arthrobotrys iridis
Arthrobotrys sphaeroides
Arthrobotrys megalospora
Arthrobotrys sinensis
Orbilia blumenaviensis
Arthrobotrys musiformis
Arthrobotrys javanica
Orbilia oligospora
Arthrobotrys conoides
Arthrobotrys flagrans
Arthrobotrys pseudoclavata
Pezizomycetes
Ascobolus immersus
Mattirolomyces terfezioides
Peziza echinospora
Kalaharituber pfeilii
Tirmania nivea
Terfezia claveryi
Terfezia boudieri
Geopyxis carbonaria
Ascodesmis nigricans
Sphaerosporella brunnea
Tricharina praecox
Picoa lefebvrei
Pyronema domesticum
Pyronema omphalodes
Trichophaea hybrida
Wilcoxina mikolae
Phymatotrichopsis omnivora
Choiromyces venosus
Tuber borchii
Tuber canaliculatum
Tuber calosporum
Tuber magnatum
Tuber mesentericum
Tuber aestivum
Tuber umbilicatum
Tuber brumale
Tuber melanosporum
Tuber indicum
Marcelleina donadinii
Gyromitra melaleuca
Verpa conica
Verpa bohemica
Leucangium carthusianum
Kalapuya brunnea
Morchella rufobrunnea
Morchella crassipes
Morchella sextelata
Morchella conica
Morchella importuna
Morchella septimelata
Pseudoverpa anthracobia
Gyromitra sphaerospora
Gyromitra californica
Gyromitra antarctica
Gyromitra splendida
Gyromitra venenata
Gyromitra esculenta
Paragyromitra xinjiangensis
Gyromitra sichuanensis
Paragyromitra infula
Paragyromitra ambigua
Hydnotrya cerebriformis
Hydnotrya variiformis
Hydnotrya cubispora
Hydnotrya tulasnei
Hydnotrya bailii
Pseudodiscina melaleucoides
Gyromitra leucoxantha
Discina geogenia
Gyromitra larryi
Gyromitra accumbens
Gyromitra korfii
Gyromitra montana
Discina gigas
Gyromitra americanigigas
Gyromitra caroliniana
Gyromitra fastigiata
Gyromitra martinii
Gyromitra brunnea
Gyromitra parma
Gyromitra mcknightii
Gyromitra ancilis
Gyromitra recurva
Gyromitra spinosospora
Gyromitra perlata
Gyromitra warnei
Sordariomycetes
Neoarthrinium moseri
Pseudomassariella vexata
Biscogniauxia mediterranea
Xylaria nigripes
Nemania serpens
Xylaria digitata
Xylaria bambusicola
Durotheca rogersii
Annulohypoxylon maeteangense
Hypoxylon trugodes
Hypomontagnella submonticulosa
Daldinia vernicosa
Pleurostoma richardsiae
Cryphonectria parasitica
Pyricularia pennisetigena
Thyridium curvatum
Sporothrix schenckii
Grosmannia clavigera
Phialemonium atrogriseum
Coniochaeta hoffmannii
Lasiosphaeria miniovina
Sordaria macrospora
Neurospora hispaniola
Neurospora crassa
Podospora pseudocomata
Podospora pseudopauciseta
Thermochaetoides thermophila
Thermothielavioides terrestris
Chaetomium strumarium
Parathielavia appendiculata
Chaetomium globosum
Thermothelomyces thermophilus
Scedosporium apiospermum
Sodiomyces alkalinus
Verticillium alfalfae
Colletotrichum fructicola
Colletotrichum lupini
Colletotrichum navitas
Colletotrichum destructivum
Ilyonectria robusta
Fusarium falciforme
Ascodesmis sphaerospora
Fusarium fujikuroi
Fusarium graminearum
Emericellopsis atlantica
Akanthomyces muscarius
Cordyceps fumosorosea
Cordyceps militaris
Drechmeria coniospora
Pochonia chlamydosporia
Ustilaginoidea virens
Trichoderma reesei
Trichoderma breve
Trichoderma virens
Leotiomycetes
Allantophomopsis lycopodina
Allantophomopsis cytisporea
Aotearoamyces nothofagi
Antarctomyces pellizariae
Pseudogymnoascus destructans
Pseudogymnoascus pannorum
Pseudogymnoascus verrucosus
Pezicula radicicola
Pezicula neosporulosa
Pseudofabraea citricarpa
Coleophoma crateriformis
Chlorociboria aeruginascens
Clarireedia homoeocarpa
Monilinia aucupariae
Monilinia laxa
Monilinia fructigena
Sclerotinia trifoliorum
Sclerotinia sclerotiorum
Botrytis aclada
Botrytis porri
Botrytis fragariae
Botrytis byssoidea
Botryotinia globosa
Amorphotheca resinae
Oidiodendron maius
Lachnellula hyalina
Gremmenia infestans
Hymenoscyphus varicosporioides
Halenospora varia
Venustampulla echinocandica
Glarea lozoyensis
Hymenoscyphus herbarum
Ascocoryne sarcoides
Podosphaera fusca
Podosphaera xanthii
Erysiphe necator
Blumeria graminis triticale
Blumeria graminis
Rhizoscyphus ericae
Hyaloscypha hepaticicola
Hyaloscypha variabilis
Hyaloscypha bicolor
Hyaloscypha finlandica
Mollisia scopiformis
Acephala macrosclerotiorum
Margaritispora aquatica
Articulospora tetracladia
Filosporella fistucella
Marssonina coronariae
Drepanopeziza brunnea
Blumeriella jaapii
Cadophora malorum
Rhynchosporium agropyri
Rhexocercosporidium sp
Lichinomycetes
Geoglossomycetes
Sabuloglossum araenarium
Trichoglossum hirsutum
Glutinoglossum americanum
Geoglossum umbratile
Geoglossum simile
Geoglossum glabrum
Xylonomycetes-Sareomycetes
Sarea resinae
Xylona heveae
Eurotiomycetes
Pyrenula aspistea
Phaeomoniella chlamydospora
Dermatocarpon miniatum
Endocarpon pusillum
Arthrocladium fulminans
Phialophora attinorum
Cyphellophora europaea
Exophiala mesophila
Cladophialophora psammophila
Phialophora tarda
Phialophora macrospora
Capronia epimyces
Capronia coronata
Exophiala sideris
Exophiala viscosa
Exophiala oligosperma
Exophiala xenobiotica
Arthroderma uncinatum
Trichophyton rubrum
Microsporum canis
Ophidiomyces ophidiicola
Uncinocarpus reesii
Coccidioides immitis
Coccidioides posadasii
Polytolypa hystricis
Helicocarpus griseus
Paracoccidioides brasiliensis
Paracoccidioides lutzii
Emergomyces orientalis
Blastomyces dermatitidis
Histoplasma mississippiense
Histoplasma capsulatum
Elaphomyces muricatus
Talaromyces marneffei
Rasamsonia emersonii
Paecilomyces niveus
Paecilomyces lecythidis
Paecilomyces variotii
Penicilliopsis zonata
Aspergillus fumigatus
Aspergillus oryzae
Aspergillus puulaauensis
Aspergillus nidulans
Monascus purpureus
Penicillium fimorum
Penicillium angulare
Penicillium subrubescens
Penicillium oxalicum
Arthoniomycetes
Chrysothrix sp
Opegrapha moroziana
Alyxoria varia
Zwackhia viridis
Arthothelium ruanum
Arthoniosp
Arthonia susa
Arthonia rubella
Dothideomycetes
Bogoriella megaspora
Bathelium albidoporum
Astrothelium macrocarpum
Astrothelium subdiscretum
Viridothelium virens
Trypethelium eluteriae
Elsinoe australis
Delphinella strobiligena
Aureobasidium pullulans
Aureobasidium subglaciale
Leptoxyphium fumago
Cladosporium austrohemisphaericum
Cladosporium cladosporioides
Dissoconium aciculare
Ramularia collocygni
Fulvia fulva
Zasmidium cellare
Saxophila tyrrhenica
Neohortaea acidophila
Baudoinia panamericana
Recurvomyces mirabilis
Rhizodiscina lignyota
Eremomyces bilateralis
Microthyrium microscopicum
Venturia effusa
Coniosporium apollinis
Aplosporella prunicola
Botryosphaeria dothidea
Diplodia corticola
Lasiodiplodia theobromae
Patellaria atrata
Cenococcum geophilum
Mytilinidion resinicola
Hysterium pulicare
Westerdykella ornata
Corynespora cassiicola
Darksidea alpha
Trematosphaeria pertusa
Boeremia exigua
Didymella exigua
Didymella glomerata
Cucurbitaria berberidis
Bipolaris victoria
Alternaria burnsii
Alternaria alternata
Alternaria ethzedia
Alternaria arbusti
Alternaria infectoria
Alternaria triticimaculans
Alternaria viburni
Alternaria conjuncta
Lichinomycetes
Candelariomycetes
Pycnora praestabilis
Candelaria pacifica
Candelina mexicana
Candelina submexicana
Lecanoromycetes
Acarospora socialis
Pleopsidium flavum
Umbilicaria hispanica
Umbilicaria pustulata
Umbilicaria deusta
Umbilicaria muhlenbergii
Umbilicaria phaea
Umbilicaria spodochroa
Umbilicaria vellea
Umbilicaria freyi
Umbilicaria grisea
Loxospora cismonica
Loxospora ochrophaea
Bachmanniomyces sp
Lignoscripta atroalba
Schaereria dolodes
Varicellaria rhodocarpa
Agyrium rufum
Dibaeis baeomyces
Icmadophila ericetorum
Stictis urceolata
Cyanodermella asteris
Gomphillus americanus
Gomphillus calycioides
Thelotrema lepadinum
Graphis scripta
Diploschistes diacapsis
Ionaspis alba
Trapelia coarctata
Ptychographa xylographoides
Xylographa trunciseda
Xylographa bjoerkii
Xylographa soralifera
Xylographa opegraphella
Xylographa carneopallida
Xylographa vitiligo
Xylographa parallela
Xylographa pallens
Toensbergia leucococca
Leptogium austroamericanum
Pectenia plumbea
Peltigera leucophlebia
Lobaria immixta
Sticta canariensis
Pseudocyphellaria aurata
Physciella chloantha
Heterodermia speciosa
Mobergia calculiformis
Physcia biziana
Physcia stellaris
Letrouitia transgressa
Teloschistes flavicans
Teloschistes peruensis
Xanthomendoza fulva
Rusavskia elegans
Xanthoria parietina
Xanthoria mediterranea
Xanthoria aureola
Xanthoria steineri
Gyalolechia ehrenbergii
Letrouitia leprolyta
Gyalolechia flavorubescens
Caloplaca ligustica
Usnochroma carphineum
Caloplaca aetnensis
Variospora aurantia
Caloplaca aegaea
Seirophora lacunosa
Seirophora villosa
Mycoblastus sanguinarius
Bacidia gigantensis
Niebla homalea
Ramalina intermedia
Puttea exsequens
Stereocaulon alpinum
Lepraria neglecta
Lepraria finkii
Cladonia grayi
Cladonia squamosa
Cladonia rangiferina
Cladonia borealis
Cladonia macilenta
Cladonia metacorallifera
Gypsoplaca macrophylla
Bryoria fremontii
Alectoria sarmentosa
Alectoria fallacina
Melanelixia glabra
Parmelia saxatilis
Canoparmelia texana
Flavoparmelia citrinescens
Parmelia tillacea
Bulbothrix africana
Menegazzia cincinnata
Bulbothrix sensibilis
Omphalora arizonica
Letharia lupina
Letharia columbiana
Imshaugia aleurites
Platismatia glauca
Cornicularia normoerica
Usnea hakonensis
Usnea strigosa
Hypogymnia subphysodes
Pseudevernia furfuracea
Arctoparmelia centrifuga
Evernia prunastri
Melanelia stygia
Flavocetraria cucullata
Kaernefeltia merrillii
Cetraria commixta
Vulpicida juniperinus
Cetraria islandica
Lichinomycetes
Coniocybomycetes
Lichinomycetes
Trizodia sp
Vezdaea acicularis
Vezdaea aestivalis
Sclerophora amabilis
Chaenotheca gracillima
Sclerophora sanguinea
Caeruleum heppii
Thelocarpon impressellum
Thelocarpon superellum
Sarcosagium campestre
Piccolia ochrophora
Phylliscum demangeonii
Peltula sp
Watsoniomyces obsoletus
Lichina confinis
Lichina pygmaea
